# A reference-guided draft genome of *Spondias dulcis* (Anacardiaceae): repeat landscape, S-locus homozygosity and gene family evolution

**DOI:** 10.64898/2026.12.28.777148

**Authors:** Thaysa Ribeiro, Cícero Almeida

## Abstract

*Spondias dulcis* is a fruit tree of the humid tropics, whereas its congener *S. tuberosa* is endemic to the Brazilian Caatinga dry forest and is the only species of the genus that develops water-storing root tubers. We assembled a reference-guided draft genome of *S. dulcis* from short reads of three accessions and used it to characterize its repetitive DNA, test the status of the gametophytic self-incompatibility (GSI) S-locus and compare gene family evolution with *S. tuberosa*. The 275.9-Mb assembly recovered 95.9% of conserved single-copy orthologs (BUSCO), had 79.3% of its length anchored in 16 pseudochromosomes and contained 31,463 protein-coding genes. Repetitive DNA made up about one third of the genome (32.8–36.7%) and was dominated by Ty3/gypsy Athila retrotransposons (∼16%) and two satellite DNA families (∼8.7%), with nearly identical composition among accessions. The S-RNase showed full dosage and no heterozygous sites in the three accessions, indicating a single S-allele in homozygous state, which is incompatible with functional GSI. Gene families classically associated with drought tolerance did not differ between the species. Instead, *S. dulcis* retained the ancestral repertoire of nucleotide-binding leucine-rich repeat (NLR) resistance genes (328 versus 188 genes in *S. tuberosa*), whereas *S. tuberosa* showed lineage-specific expansions, notably a gibberellin 20-oxidase (GA20ox) subfamily with 21 copies, against four single-copy genes in *S. dulcis*, a candidate for root tuber development. This genome is a resource for genetic improvement and comparative genomics in *Spondias*.

## 1. Introduction

The genus *Spondias* L. (Anacardiaceae) comprises about 18 species distributed across tropical Asia and the Americas (Mitchell and Daly 2015). In the Americas, the most common species are *S. tuberosa*, *S. mombin* and *S. purpurea*, together with hybrids such as umbu-cajá (*S. bahiensis*) (Machado et al. 2015). The genus has a conserved karyotype, with 2n = 32 (Almeida et al. 2007), little divergent chloroplast and mitochondrial genomes (Martins et al. 2019; Santos and Almeida 2019) and limited diversification of the repetitive fraction (Martins et al. 2026). The genome sequence of *S. tuberosa* (Almeida et al. 2026) has advanced our understanding of the evolution of the genus and of the relationships among species and hybrids.

Among the species cultivated in Brazil, *S. dulcis* Parkinson, known as cajarana or cajá-manga (ambarella), is native to Southeast Asia and Oceania (Mitchell and Daly 2015). It is a tree 10–20 m tall, but a dwarf variant has been observed and cultivated in several regions of Brazil. Chloroplast genomes are available for the species (Martins et al. 2026; Santos et al. 2026), but its nuclear genome has not been studied. In a genome-skimming study aimed at detecting hybrids, *S. dulcis* accessions showed low heterozygosity, unlike *S. tuberosa* (Santos et al. 2026). This difference is consistent with self-fertilization in *S. dulcis*, in contrast with the gametophytic self-incompatibility described in *S. tuberosa* (Silva et al. 2026). It may also reflect a founder effect of the introduction of the species into Brazil, or clonal propagation.

Plant genomes have been sequenced with short (Illumina) and long reads (PacBio and Oxford Nanopore), alone or in combination. Long reads produce more complete and contiguous assemblies (Michael and VanBuren 2020; Marx 2023), but short reads still allow accurate assemblies of the gene space, particularly for small genomes (Schatz et al. 2012). The chromosome-scale genome of *S. tuberosa*, obtained with PacBio and Hi-C (Almeida et al. 2026), can serve as a reference to order and orient assemblies of other species of the genus into pseudochromosomes with tools such as RagTag (Alonge et al. 2022). Reference-guided pseudochromosomes limit analyses of synteny and rearrangements, because they inherit the order of the reference. Even so, they allow the study of gene families, gene family expansion and contraction, repetitive DNA and candidate genes for traits of interest.

The aim of this study was to assemble and characterize a draft nuclear genome of *S. dulcis* from short reads, anchored into pseudochromosomes using the *S. tuberosa* genome as reference. With this resource, we tested three hypotheses:(1)*S. tuberosa* and *S. dulcis* differ in the composition and abundance of repetitive DNA, particularly LTR retrotransposons and satellite DNA. (2) The evolution of *S. tuberosa* in seasonally dry forest (Caatinga) and of *S. dulcis* in humid forests resulted in distinct expansions and contractions of gene families, including those associated with the response to water stress. (3) The S-RNase-based self-incompatibility system, active in *S. tuberosa*, does not operate in *S. dulcis*. If so, accessions should be homozygous at the S-locus, which would be incompatible with functional gametophytic self-incompatibility and would explain the low heterozygosity of the species.

## 2. Materials and methods

### 2.1 Plant material and sequencing data

We used paired-end Illumina data (2 × 150 bp) from three *S. dulcis* accessions: an accession from Indonesia (libraries DRR186130 and DRR186131, available at DDBJ/SRA), the dwarf accession mirim (SRR38679518) and the normal-sized accession cajarana (SRR38680741) (Santos et al. 2026). Because no single accession had sufficient coverage for assembly, the four libraries of the three accessions (15.39 Gb) were combined, providing ∼56× coverage of the assembly. The chromosome-scale genome of *S. tuberosa* (hap1 and hap2) (Almeida et al. 2026) was used as the reference for anchoring and as the source of self-incompatibility gene sequences. The *S. dulcis* plastomes of cajarana and mirim were assembled from these same data and have been published (Martins et al. 2026 and Santos et al. 2026, respectively).

### 2.2 Assembly and quality assessment

Reads were assembled with SPAdes v.4.3.0 (Bankevich et al. 2012; Prjibelski et al. 2020) with k = 67, and only contigs ≥ 500 bp were retained. Contiguity was assessed with QUAST v.5.3.0 (Gurevich et al. 2013) for both the contig and the pseudochromosome assemblies. Gene-space completeness was estimated with BUSCO v5.8.0 (Manni et al. 2021) against the eudicots_odb10 lineage (n = 2,326), in genome mode (miniprot predictor) and protein mode; the eukaryota_odb10 lineage (n = 255) was used as a complementary assessment. Base accuracy (QV) and k-mer completeness were estimated with Merqury (Rhie et al. 2020) from a Meryl database (k = 21) of all reads, on the Galaxy platform. The k-mer coverage of each contig was taken from the SPAdes header and used in the cleaning and dosage steps.

### 2.3 Removal of contaminants and organellar sequences, and preservation of satellites

Contamination was identified by combining protein taxonomy, GC content and coverage. Contigs carrying proteins classified as bacterial by PANNZER2 (section 2.6), with k-mer coverage < 8× and GC > 50%, were considered contaminants. In a second step, contigs with GC > 55%, coverage < 80× and no eukaryotic genes were also removed. Because *S. dulcis* has a GC-rich satellite DNA (Martins et al. 2026), all candidate contigs were tested for tandem structure: contigs with identity ≥ 0.75 between the sequence and itself shifted by the monomer period were retained. Organellar contigs were identified by BLASTN (Camacho et al. 2009) and by the fraction of exact k-mers (k = 31) shared with the *S. dulcis* plastome (MK405229) and the *S. tuberosa* mitogenome (MN057921), and were removed when ≥ 20% of k-mers were shared (or ≥ 40% of the length aligned) and k-mer coverage was ≥ 10× the nuclear median; two of them, placed on pseudochromosomes 3 and 16, were replaced by Ns to preserve coordinates. From the initial assembly (281.4 Mb in 36,303 contigs; N50 = 25.7 kb), 3,836 contaminant contigs (4.8 Mb; Table S1) and 16 organellar contigs (57 kb; Table S2) were removed, and 41 GC-rich contigs with tandem structure (∼370-bp monomer) were retained as satellite DNA. The cleaned assembly and annotation were generated with custom Python and Bash scripts that remove the listed contigs from the FASTA file and the associated genes from the GFF file. For k-mer analyses, read pairs from organellar and contaminant contigs were removed by competitive mapping with minimap2 (Li 2018) and SAMtools (Danecek et al. 2021).

### 2.4 Reference-guided pseudochromosomes

Cleaned contigs were ordered and oriented with RagTag v2.1.0 (Alonge et al. 2022), scaffold module, using the *S. tuberosa* chromosomes as reference and minimap2 with the asm10 preset. Only placements with grouping confidence ≥ 0.5, location confidence ≥ 0.3 and orientation confidence ≥ 0.3 were kept. Gaps between contigs were represented by 100 Ns, without size estimation, and unplaced contigs were kept as independent sequences. The analysis was run on the Galaxy platform (Galaxy Community 2026).

### 2.5 Genome size and ploidy

Canonical k-mers (k = 21) from all libraries were counted with Jellyfish v2 (Marçais and Kingsford 2011). The resulting histogram was analysed with GenomeScope2 (Ranallo-Benavidez et al. 2020), assuming ploidy 2, to estimate haploid genome size, repetitive fraction and error rate. Ploidy was assessed with Smudgeplot (Ranallo-Benavidez et al. 2020) on the same k-mer set. Heterozygosity was also estimated per accession, but the model did not converge with the available coverage. The estimate from the pooled reads was not used, because it mixes within- and between-accession variation.

### 2.6 Gene prediction and functional annotation

Protein-coding genes were predicted with Helixer v 0.3.8; land_plant model (Stiehler et al. 2021; Holst et al. 2023). The longest isoform of each gene was selected with AGAT v1.5.1 (Dainat 2025), and proteins were extracted after removing the terminal stop codon and replacing internal stops with X. Functional annotation (descriptions and GO terms) was performed with PANNZER2 (Törönen et al. 2018), with *Spondias dulcis* as the query species; only GO terms with ARGOT PPV ≥ 0.5 were considered. Proteins derived from transposable elements (reverse transcriptase, integrase, gag, polyprotein and similar) were identified from the PANNZER2 descriptions and removed from the gene set (1,203 genes). Annotation completeness was assessed with BUSCO in protein mode.

### 2.7 Repetitive DNA

Repetitive DNA composition was estimated directly from reads for each accession with two independent approaches. For RepeatExplorer2 and TAREAN (Novák et al. 2017, 2020), reads from the cleaned libraries were randomly subsampled to the same number per accession (∼247,000 reads, ∼0.13× genome coverage), renamed with an accession code (CAJ, IND and MIR) and analysed together in comparative mode, so that clusters are shared among accessions; protein-domain annotation used the default REXdb Viridiplantae database. Clusters representing ≥ 0.01% of the reads were classified from their automatic annotation; satellites were identified by TAREAN and by k-mer similarity to *S. dulcis* satellite monomers, and plastid and mitochondrial clusters were excluded before proportions were calculated. As an independent estimate, 2 million R1 reads per accession were analysed with dnaPipeTE v.1.4c (Goubert et al. 2015), with two Trinity samples of 190,000 reads (∼0.1× coverage each) and RM_t = 0.2. Trinity components were annotated with a custom library combining the RepeatExplorer2 contigs, labelled with their REXdb lineage, and the RepeatModeler2 families (below), and the proportion of each class was calculated from the bases of the reads assigned to its components.

In the assembly, a *de novo* repeat library was built with RepeatModeler2 v2.0.5 (Flynn et al. 2020), with the structural LTR module (-LTRStruct), and its families were classified with TEsorter (Zhang et al. 2022) against the REXdb plant database; the TEsorter lineage was adopted for “Unknown” families and as a refinement within the same superfamily. This library was combined with the contigs of the significant RepeatExplorer2 clusters, labelled with their REXdb lineage or as satellite DNA, and the assembly was masked with RepeatMasker 4.2.3 (rmblastn 2.14.1) (Smit et al. 2013–2015) using the combined library. Class proportions were calculated from the RepeatMasker output, assigning each base to its highest-scoring hit.

### 2.8 Self-incompatibility genes

Seven proteins of the *S. tuberosa* self-incompatibility system (S-RNase, three SLF-type F-box proteins, Cullin1, RBX1 and an additional SCF-complex component) (Silva et al. 2026) were compared with the *S. dulcis* proteome by Smith-Waterman local alignment (BLOSUM62; gap opening 11, extension 1). For the candidate S-RNase, we checked the reading frame, signal peptide, catalytic sites CAS I and CAS II and isoelectric point. *S. dulcis* T2 RNases, identified by the GO term “ribonuclease T2 activity”, were added to an alignment of *S. tuberosa* and reference (UniProt) T2 RNases with MAFFT --add --keeplength (Katoh and Standley 2013). The phylogeny was inferred with IQ-TREE 2 (Minh et al. 2020) under the WAG+R4 model, with SH-aLRT and UFBoot2 support (1,000 replicates each; Hoang et al. 2018). Gene positions on the pseudochromosomes were obtained from the RagTag AGP file.

To test for homozygosity at the S-locus, reads from each accession were mapped to the cleaned assembly with BWA-MEM2 (Vasimuddin et al. 2019), and duplicates were removed with SAMtools. Variants were called jointly with BCFtools (Danecek et al. 2021), with minimum mapping and base quality of 20, QUAL ≥ 30 and depth ≥ 6 per accession. For the S-RNase, the SLFs, the other T2 RNases and all CDSs in the genome, we calculated per accession: (i) dosage, as the mean CDS depth divided by the genome-wide median CDS depth; and (ii) the density of heterozygous sites per callable kb. Read pairs with one mate on the S-RNase contig and the other on SLF contigs were counted as evidence of physical linkage.

### 2.9 Comparative genomics

Orthogroups were inferred with OrthoVenn3 (Sun et al. 2023) from the proteomes (longest isoform per gene) of eight Sapindales species: *S. dulcis* (this study), *S. tuberosa* (Almeida et al. 2026), *Mangifera indica* (Wang *et al. 2020*), *Anacardium occidentale* (Capelari *et al. 2021*; Savadi *et al. 2022*), *Pistacia vera* (Kafkas *et al. 2023*) and *P. integerrima* (Bibi et al. 2022) (Anacardiaceae), and *Acer yangbiense* (Yang et al. 2019) and *A. negundo* (McEvoy et al. 2021) (Sapindaceae), used as outgroup. The species phylogeny was inferred from single-copy orthogroups, and divergence times were estimated in OrthoVenn3 with three calibrations obtained from TimeTree (Kumar et al. 2022; https://timetree.temple.edu/): *A. negundo*–*P. vera* (Sapindaceae–Anacardiaceae), 76 Ma; *M. indica*–*S. dulcis* (crown Anacardiaceae), 61 Ma; and *M. indica*–*A. occidentale*, 40 Ma. Gene family expansion and contraction were analysed with CAFE5 (Mendes et al. 2020) on the dated tree, under the base model with a single birth–death rate (λ). Families with p < 0.05 were considered to have significantly variable size, and the direction of change on each branch was obtained from the ancestral reconstruction. Families that changed on the *S. dulcis* branch were also tested for significance on that branch (p < 0.05). Families were annotated through the *S. dulcis* genes they contain (PANNZER2 descriptions and GO terms, section 2.6), and GO enrichment among genes of expanded, contracted and lineage-specific families was tested against all *S. dulcis* genes assigned to orthogroups (one-sided Fisher’s exact test, Benjamini–Hochberg correction, FDR < 0.05). To identify assembly artefacts, we examined protein length, number of contigs per family and overlap with repeats masked by RepeatMasker.

To compare the two *Spondias* species in both directions, the 448 *S. tuberosa* genes in the 97 families significantly expanded in *S. tuberosa* in a previous seven-species Anacardiaceae analysis (CAFE5, p < 0.05; OrthoVenn3) (Almeida et al. 2026) were mapped onto the eight-species orthogroups of this study, and the number of genes per species was recorded for each family (Table S3). Families annotated as gibberellin 20-oxidase (GA20ox) were further examined. *S. tuberosa* and *S. dulcis* GA20ox-like proteins were aligned, together with Arabidopsis and rice GA20ox, GA3ox and GA2ox proteins and flavanone 3-hydroxylase (F3H; outgroup) retrieved from UniProt, with MAFFT --auto (Katoh and Standley 2013); the alignment was trimmed with trimAl -gappyout (Capella-Gutiérrez et al. 2009) and a maximum-likelihood tree was inferred with IQ-TREE 3.1.4 (Wong et al. 2025) under the best-fit model (Q.PFAM+I+G4, ModelFinder), with 1,000 ultrafast bootstrap and 1,000 SH-aLRT replicates. Proteins outside the 2-oxoglutarate-dependent dioxygenase (2ODD) family were removed. To rule out collapse of near-identical copies in the short-read assembly, the dosage of each *S. dulcis* gene of the GA20ox subfamily (CDS depth / median CDS depth of the accession) was measured in the three accessions from the BWA-MEM2 alignments, and the assembly was searched for additional homologous contigs.

## 3. Results

### 3.1 Assembly and quality

The final assembly comprises 275.9 Mb in 32,296 sequences, with 0.02% gaps and 32.3% GC (Table 1). Gene-space completeness was high: BUSCO (eudicots_odb10, n = 2,326) recovered 95.9% complete genes in the assembly, with only 0.6% duplicated, and 95.4% in the predicted proteome (Fig. S1). Merqury estimated a QV of 54.0 (error rate 4.0 × 10⁻⁶) and a k-mer completeness of 94.2%. The k-mer spectrum (Fig. S2b) showed a single peak of assembly k-mers at the homozygous coverage, no peak at half that coverage and very few duplicated k-mers, indicating a collapsed and largely homozygous assembly. Because the same reads were used for assembly and evaluation, the QV should be interpreted as agreement with the data rather than as independent accuracy. Seventy-three complete BUSCO genes (3.3%) contained internal stop codons, attributable to residual base errors or pseudogenes.

**Table 1.** Assembly and annotation statistics of *Spondias dulcis*.

| **Metric** | **Value** |
|---|---|
| Estimated genome size (GenomeScope2) | 280.4 Mb |
| Assembly size (excluding gaps) | 275.9 Mb |
| Sequences | 32,296 |
| Contig N50 | 25.7 kb |
| GC | 32.3% |
| Pseudochromosomes (anchored) | 16 (218.9 Mb; 79.3%) |
| Scaffold N50 (pseudochromosomes) | 13.5 Mb |
| BUSCO, genome (eudicots_odb10) | C 95.9% [S 95.3%, D 0.6%], F 2.9%, M 1.2% |
| BUSCO, proteins (eudicots_odb10) | C 95.4% [S 94.4%, D 1.1%], F 3.1%, M 1.5% |
| QV / k-mer completeness (Merqury) | 54.0 / 94.2% |
| Protein-coding genes | 31,463 |
| Repetitive DNA (RepeatMasker) | 41.0% |

C, complete; S, single-copy; D, duplicated; F, fragmented; M, missing.

### 3.2 Genome size and ploidy

GenomeScope2 estimated a haploid genome size of 280.4 Mb (278.0–283.0 Mb), with 44.4% repetitive sequence and an error rate of 1.1% (Fig. 1a; Fig. S2a). The assembly represents ∼98% of this size. Smudgeplot indicated a diploid genome (Fig. 1b), with a single AB cluster, in agreement with the chromosome number of the genus (2n = 32). Heterozygosity could not be estimated: the libraries come from different accessions, and per-accession coverage was insufficient for model fitting; the value obtained from pooled reads mixes within- and between-accession variation and is not reported.

**Fig. 1.**
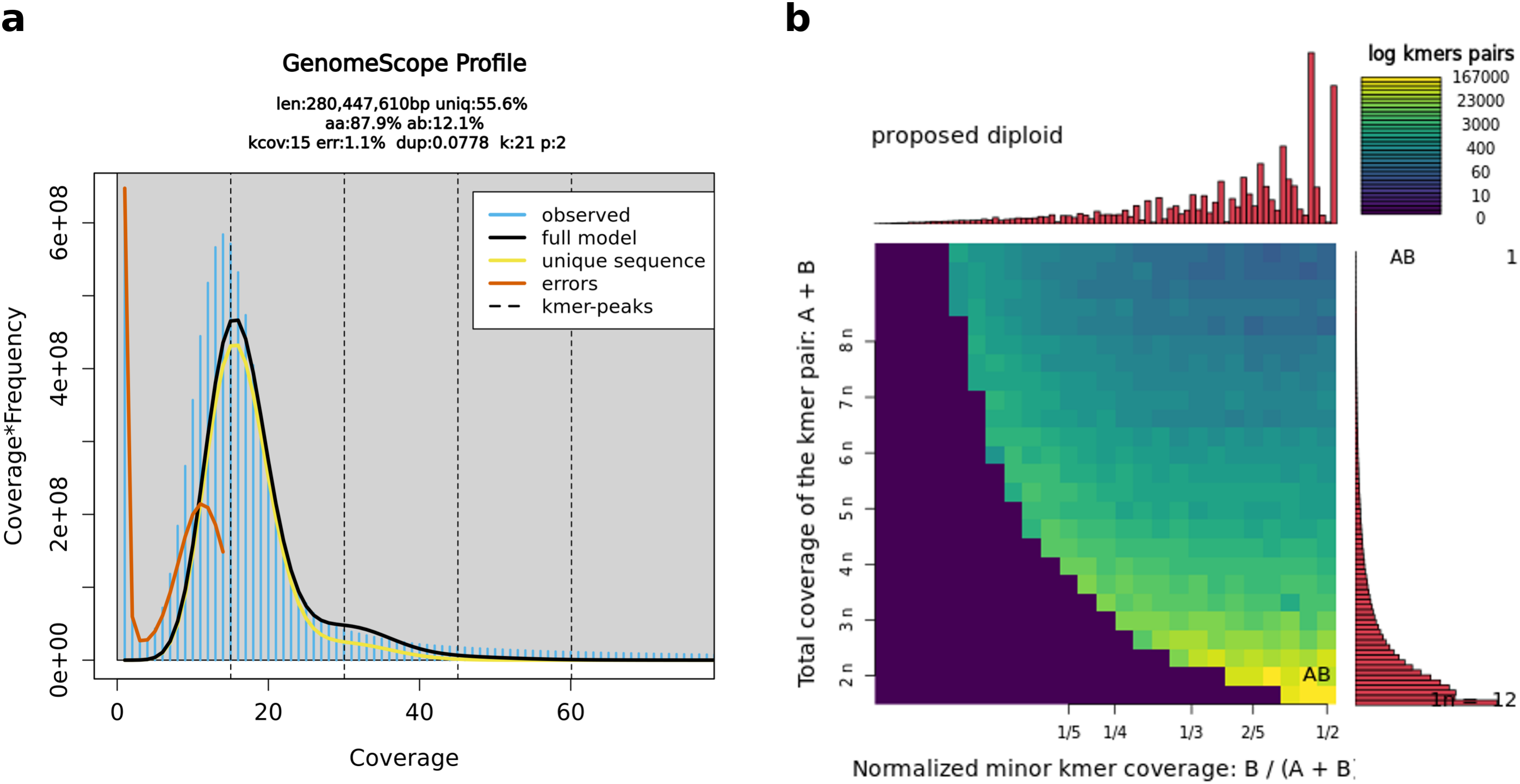
Genome size and ploidy (k = 21) of *S. dulcis*. (a) GenomeScope2 profile from all reads (280.4 Mb; per-haplotype k-mer coverage of 15×). (b) Smudgeplot, with a single AB cluster, consistent with a diploid genome.

### 3.3 Pseudochromosomes

RagTag anchored 10,802 contigs, totalling 218.9 Mb (79.3% of the assembly), into 16 pseudochromosomes, matching the haploid chromosome number of the genus. Pseudochromosomes range from 9.5 to 24.8 Mb (N50 = 13.5 Mb; L50 = 9) and contain 10,786 gaps of 100 Ns. All placements met the confidence thresholds; applying these thresholds removed 191 contigs (4.6 Mb) from ambiguous positions relative to the default parameters. The 21,496 unplaced contigs (57.0 Mb) are short (mean ∼2.7 kb) and mostly repetitive (68.4% masked, versus 26–38% for pseudochromosomes). Of the 31,463 genes, 24,780 (78.8%) are located on pseudochromosomes. Along the pseudochromosomes, gene density was higher towards the chromosome ends, whereas *Gypsy* and *Copia* were concentrated in central regions, a pattern consistent with retrotransposon-rich pericentromeric regions (Fig. 2). Mean density was 113 genes/Mb (maximum 239 genes/Mb in 500-kb windows), and GC content ranged from 29.5% to 36.8% among windows.

**Fig. 2.**
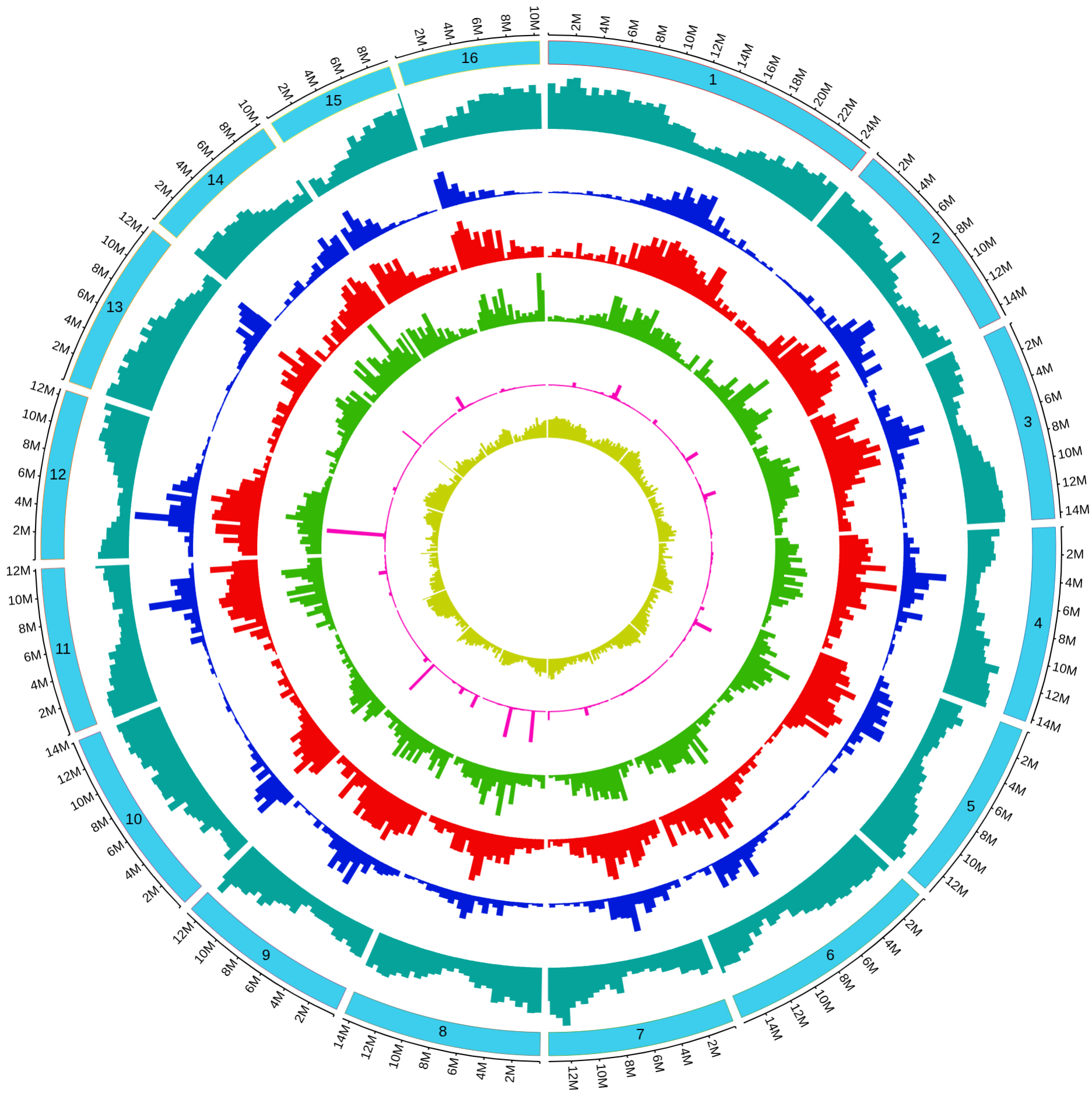
Distribution of genes and repetitive DNA along the 16 pseudochromosomes of *S. dulcis*, in 500-kb windows. From outside to inside: pseudochromosomes (Mb), gene density (Helixer), LTR Ty3/*Gypsy*, LTR Ty1/*Copia*, DNA transposons, satellite DNA and GC content.

### 3.4 Gene and functional annotation

Helixer predicted 31,463 protein-coding genes. Proteins have a median length of 285 amino acids; 4,824 (15.3%) are shorter than 100 amino acids, partly reflecting assembly fragmentation. PANNZER2 assigned a functional description to 23,846 genes (75.8%) and GO terms (PPV ≥ 0.5) to 20,411 (64.9%): 16,532 with molecular function, 13,934 with biological process and 10,997 with cellular component terms. The largest families include receptor kinases, PPR proteins, disease resistance proteins, E3 ubiquitin ligases, F-box proteins, NAC and WRKY transcription factors, peroxidases and glycosyltransferases.

### 3.5 Repetitive DNA

Read-based estimates indicate that repetitive DNA makes up about one third of the *S. dulcis* genome and that its composition is highly similar among the three accessions (Table 2; Fig. 3). In the comparative RepeatExplorer2 analysis, significant clusters accounted for 34.7% (cajarana), 33.1% (Indonesia) and 32.8% (mirim) of the nuclear genome, and dnaPipeTE gave 36.7%, 34.0% and 33.5%. Both methods ranked the classes in the same order. LTR retrotransposons of the Ty3/*gypsy* Athila lineage were the most abundant (15.7–16.7% in RepeatExplorer2; 12.4–13.6% in dnaPipeTE), followed by satellite DNA (8.6–8.8%; 6.2–8.1%) and Ty1/*copia* (3.3–3.6%, mainly Tork, Angela, Bianca and SIRE; 3.4–4.0%). CRM chromoviruses, other Ty3/*gypsy* lineages, unclassified LTR elements, LINEs, DNA transposons (mainly MuDR) and 45S and 5S rDNA each accounted for ≤ 1.8%.

**Fig. 3.**
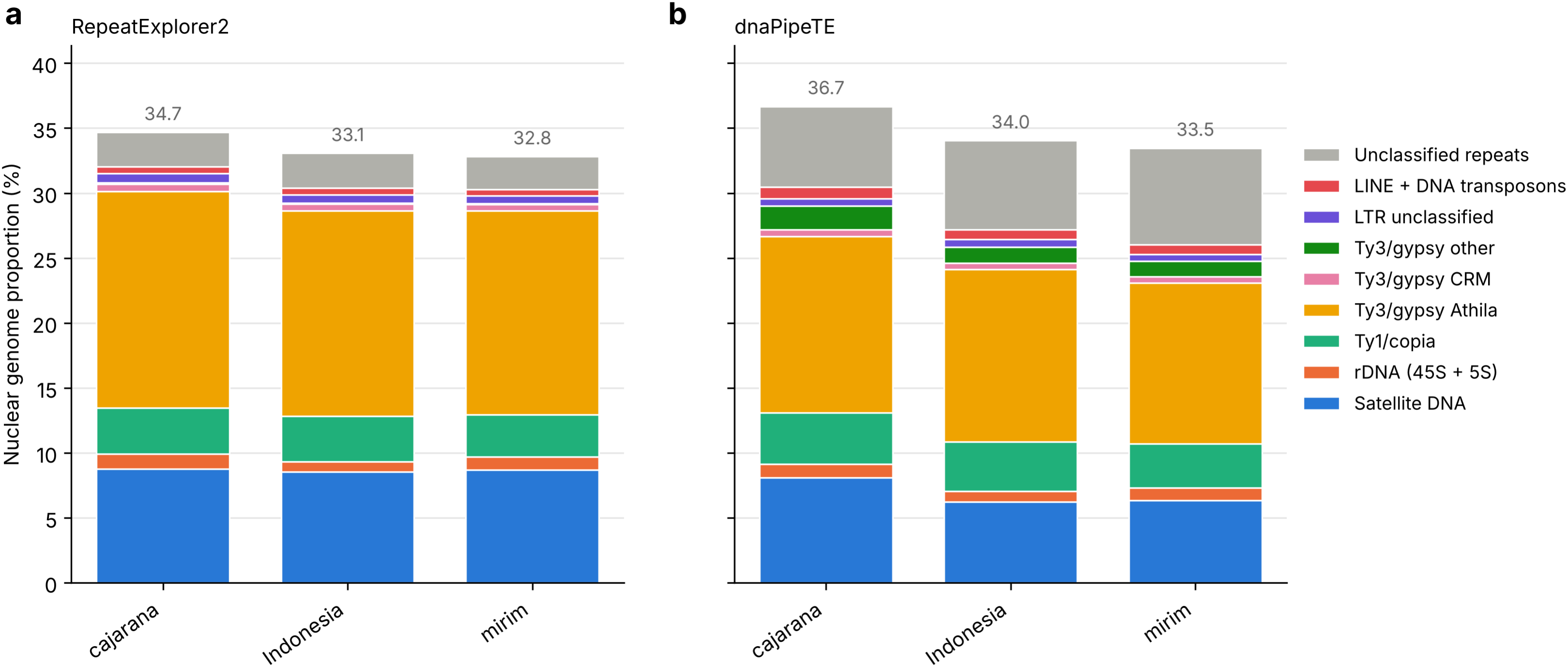
Repetitive DNA composition of three *S. dulcis* accessions estimated from reads. (a) RepeatExplorer2 comparative analysis (∼247,000 reads per accession; clusters ≥ 0.01% of reads; organellar clusters excluded). (b) dnaPipeTE (two samples of 190,000 reads per accession; components annotated with a custom library of RepeatExplorer2 contigs and RepeatModeler2 families). Values above the bars are the total repetitive fraction (% of the nuclear genome), excluding simple and low-complexity repeats.

**Table 2.** Repetitive DNA composition (% of the nuclear genome) of three *Spondias dulcis* accessions estimated from reads with RepeatExplorer2 and dnaPipeTE, and in the assembly with RepeatMasker.

|  | **RepeatExplorer2 (reads)** |  |  | **dnaPipeTE (reads)** |  |  | **RepeatMasker** |
| **Class** | **cajarana** | **Indonesia** | **mirim** | **cajarana** | **Indonesia** | **mirim** | **Assembly** |
|---|---|---|---|---|---|---|---|
| Satellite DNA | 8.75 | 8.56 | 8.69 | 8.08 | 6.24 | 6.33 | 0.24 |
| rDNA (45S + 5S) | 1.15 | 0.77 | 1.00 | 1.05 | 0.82 | 1.00 | 0.04 |
| Ty1/*copia* | 3.58 | 3.50 | 3.26 | 3.97 | 3.81 | 3.39 | 6.96 |
| Ty3/*gypsy* Athila | 16.67 | 15.83 | 15.70 | 13.56 | 13.25 | 12.37 | 4.01 |
| Ty3/*gypsy* CRM | 0.56 | 0.50 | 0.48 | 0.54 | 0.48 | 0.49 | 0.92 |
| Ty3/*gypsy* other | 0.09 | 0.09 | 0.08 | 1.82 | 1.24 | 1.18 | 1.89<sup>a</sup> |
| LTR, unclassified | 0.71 | 0.65 | 0.59 | 0.55 | 0.61 | 0.54 | 0.91<sup>b</sup> |
| LINE + DNA transposons | 0.53 | 0.52 | 0.49 | 0.93 | 0.73 | 0.75 | 3.74<sup>c</sup> |
| Unclassified repeats | 2.64 | 2.65 | 2.52 | 6.19 | 6.86 | 7.42 | 20.44 |
| Simple and low-complexity repeats | — | — | — | 0.01 | 0.00 | 0.01 | 1.87 |
| **Total** | **34.7** | **33.1** | **32.8** | **36.7** | **34.0** | **33.5** | **41.0** |

RepeatExplorer2: comparative analysis (clusters ≥ 0.01% of reads; organellar clusters excluded). RepeatMasker: assembly masked with the combined library dulcis\_RE2\_RM2.lib, each base assigned to its highest-scoring hit (% of the assembly excluding gaps). Totals exclude simple and low-complexity repeats for the read-based methods. <sup>a</sup> Retand, Tekay and other lineages (1.37%) and Ty3/gypsy elements not assigned to a lineage (0.52%). <sup>b</sup> LTR elements not assigned to Copia or Gypsy, including retroviral-like elements. <sup>c</sup> DNA transposons (2.80%), LINEs (0.42%), Helitrons (0.41%), SINEs (0.10%) and Penelope (0.01%).

Satellite DNA comprised two major families shared by all accessions (Table S4): a GC-rich family (58–66% GC; clusters CL4, CL8, CL9, CL20, CL41 and CL82), related to the previously described ∼370-bp monomer, which accounted for 4.5–5.0% of the genome, and a family with a 145-bp monomer (42% GC; CL1, CL25, CL35 and CL50), which accounted for 3.4–4.1%. Two minor AT-rich satellites (CL57 and CL83) were also identified (∼0.1% together). The only qualitative difference among accessions was CL41, a GC-rich satellite variant (57.7% GC) represented by 992 reads in Indonesia (0.40%) and 358 reads in cajarana (0.15%) but not detected in mirim. None of the satellites shares k-mers with the 45S rDNA unit.

In the assembly, RepeatMasker masked 41.0% of the sequence (excluding gaps; Table 2). Ty1/*copia* accounted for 6.96% (mainly Tork, Ale, Angela and Bianca) and Ty3/*gypsy* for 6.82% (Athila 4.01%, CRM 0.92%, Retand, Tekay and other lineages 1.37%, unresolved 0.52%); other LTR elements accounted for 0.91%, DNA transposons, LINEs, SINEs and Helitrons for 3.74%, rDNA for 0.04%, satellites for 0.24%, simple and low-complexity repeats for 1.87%, and unclassified repeats for 20.44%. The under-representation of Athila and satellites in the assembly relative to the reads (∼16% and ∼8.7%) reflects the collapse of recent, homogeneous copies: the GC-rich satellite, with ∼13–14 Mb estimated from reads, has only ∼52 kb assembled. Conversely, Ty1/*copia*, older and more divergent, is better represented in the assembly than in the reads. Most unclassified repeats correspond to low-copy RepeatModeler2 families without coding domains, which are absent from the high-abundance read clusters.

### 3.6 Self-incompatibility

All seven genes of the *S. tuberosa* self-incompatibility system have orthologs in *S. dulcis*. The SCF-complex components (Table S5; Cullin1, RBX1 and the scaffold_1 component) share 95–99% identity. The SLF-type F-box genes share 86–87%: the ortholog of the SLF adjacent to the S-RNase lies on a contig with three F-box genes, and both SLF contigs were placed on pseudochromosome 3 (13.04–13.14 Mb). The two contigs carry four SLF genes in total, all of which were included in the dosage analysis (Table 3). The candidate *S. dulcis* S-RNase (232 amino acids) shares 70% identity with that of *S. tuberosa*, versus at most 47% with any other T2 RNase in the genome. It has a complete reading frame, a signal peptide, both catalytic histidines (CAS I and CAS II) and a basic isoelectric point (9.2); its divergence from *S. tuberosa* is concentrated in the hypervariable region, a pattern typical of distinct S-alleles. The S-RNase contig was not placed on the pseudochromosomes, and no read pair linked it to the SLF contigs.

**Table 3.** Dosage (CDS depth relative to the accession median) and heterozygous sites at the S-locus in three *Spondias dulcis* accessions.

| **Gene** | **cajarana** | **Indonesia** | **mirim** | **Heterozygous sites** |
|---|---|---|---|---|
| S-RNase | 1.31 | 0.86 | 0.88 | 0 / 0 / 0 |
| SLF (4 genes) | 0.83–1.14 | 0.88–1.15 | 1.16–1.45 | 0 |
| Control T2 RNases (7 genes) | 0.83–1.26 | 0.94–1.24 | 0.74–1.02 | 0 |
| Class III T2 (NODE_10156) | 2.26 | 2.10 | 2.12 | 1 site, identical in all three |
| Median CDS coverage | ~8× | ~13× | ~8× | — |

Dosage ~1 indicates that the accession carries the reference allele in both copies; ~0.5 would indicate a second, divergent allele.

In the T2 RNase phylogeny (Fig. S3), the *S. dulcis* S-RNase was sister to the two *S. tuberosa* S-RNase alleles (SH-aLRT/UFBoot 97.6/100), within a class III clade that includes a *Citrus limon* T2 (98.7/99). The other *S. dulcis* T2 RNases showed 1:1 orthology with *S. tuberosa* (class I: 4 genes; class II: 1 gene; basal S-like: 2 genes). Two *S. dulcis* class III T2 RNases (NODE_6880 and NODE_10156) grouped with *Citrus* T2 RNases without an ortholog in *S. tuberosa*; the first lacks the CAS II histidine, and the second is present as two collapsed copies (dosage ∼2.1–2.3 in the three accessions).

In all three accessions, the S-RNase showed full dosage (cajarana 1.31; Indonesia 0.86; mirim 0.88), with no heterozygous or homozygous-alternative sites (Table 3; Table S6). This pattern indicates that the three accessions, of Asian and Brazilian origin, carry the same S-allele in homozygous state, a condition incompatible with functional gametophytic self-incompatibility. A second, divergent allele that would not map to the reference would reduce dosage to ∼0.5 in the carrier accession. The SLF genes (0.83–1.45) and the control T2 RNases (0.74–1.26) also showed dosage close to 1.

### 3.7 Comparative genomics

OrthoVenn3 clustered the proteins of the eight species into 32,558 orthogroups, of which 14,191 are shared by all species and 4,962 are single-copy (Fig. 4b). In *S. dulcis*, 24,099 genes (76.6%) were assigned to 20,340 orthogroups, a number similar to that of the other species (19,212–22,863). We identified 360 *S. dulcis*-specific orthogroups (1,744 genes), versus 66 for *S. tuberosa*; 1,212 orthogroups are specific to *Spondias* and 667 to the six Anacardiaceae. One hundred and thirty orthogroups present in the other seven species have no *S. dulcis* member, versus 93 for *S. tuberosa*, a difference partly attributable to assembly fragmentation.

**Fig. 4.**
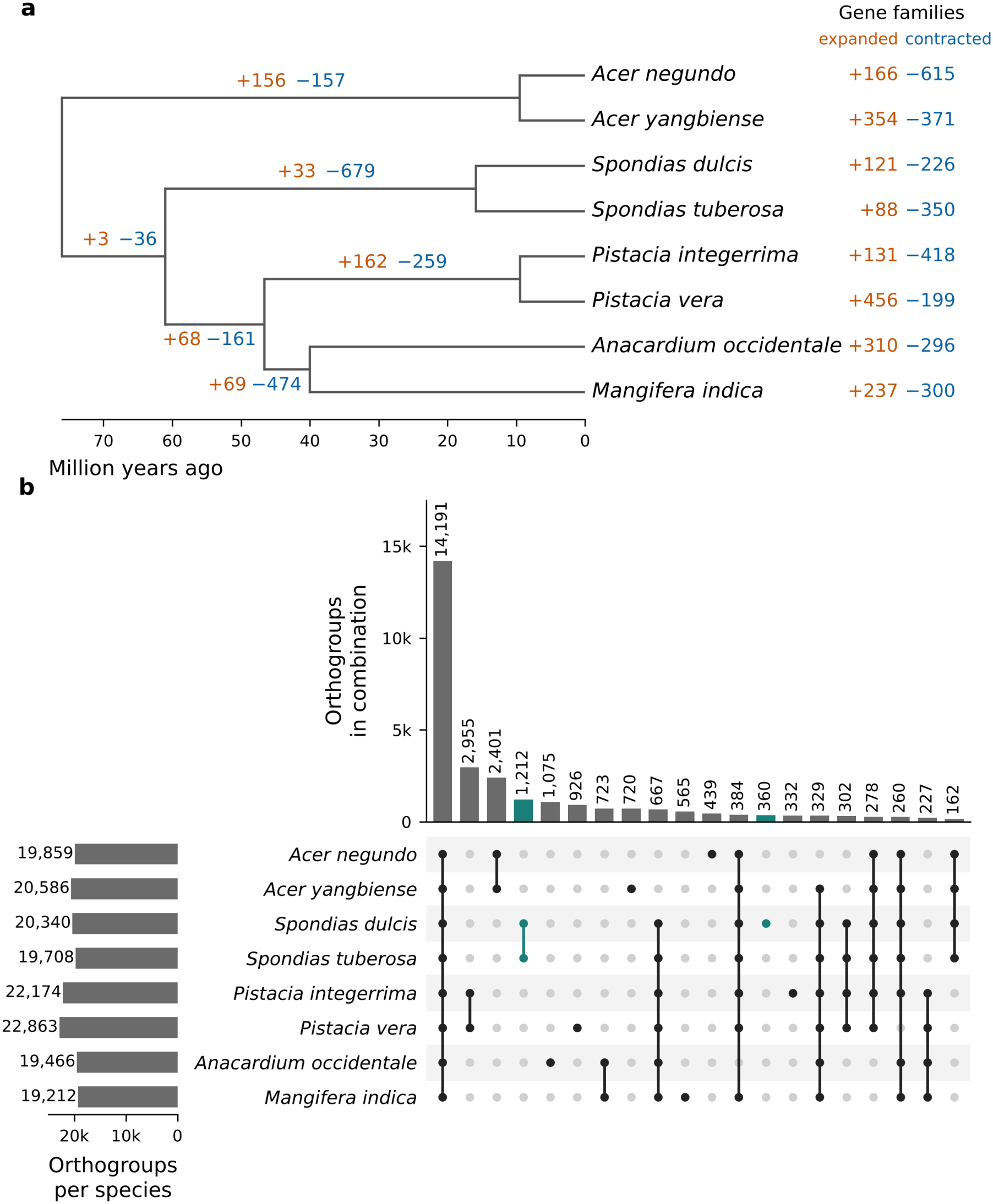
Comparative genomics of *S. dulcis* and seven other Sapindales. (a) Time-calibrated tree based on 4,962 single-copy orthogroups, with calibrations at 76, 61 and 40 Ma, showing the number of families with significant expansion (+) and contraction (−) on each branch (CAFE5, p < 0.05); scale in million years. (b) UpSet plot of orthogroups shared among species; horizontal bars show the number of orthogroups per species.

The *S. dulcis*-specific orthogroups mostly reflect assembly residues: 41% of their proteins are shorter than 100 amino acids (15% in the proteome) and 70% lack a functional description. The most enriched term (Table S7), cytokinin biosynthesis (194 genes; FDR < 10⁻^200^), corresponds to 211 short ORFs similar to cytokinin riboside 5’-monophosphate phosphoribohydrolase (LOG) (median 135 amino acids), one per contig, on 207 mostly unplaced contigs, 96% of which are masked by a single RepeatModeler2 repeat family (rnd-1_family-108). This is therefore a repetitive element carrying a LOG domain, rather than an expansion of cytokinin genes. The other enriched terms (NADH dehydrogenase, reverse transcriptase, integrase and transposition) indicate nuclear insertions of mitochondrial DNA and residual transposable elements.

The phylogeny recovered *Spondias* as sister to the *Pistacia* + (*Anacardium* + *Mangifera*) clade, with maximum support at all nodes (Fig. 4a). With the 76, 61 and 40 Ma nodes calibrated, the divergence between *S. dulcis* and *S. tuberosa* was estimated at ∼15.9 Ma, the split between *Pistacia* and *Anacardium* + *Mangifera* at ∼46.6 Ma, and the divergences within *Pistacia* and *Acer* at ∼9.4 and ∼9.5 Ma. CAFE5 estimated λ = 0.0026 and identified 1,617 of 17,876 families with significant size variation (Fig. 4a; Tables S8–S10). Contractions predominated on the branch leading to the common ancestor of *Spondias* (33 expansions and 679 contractions), the largest number of changes among internal branches. After the split, *S. tuberosa* accumulated more contractions than *S. dulcis* (350 versus 226), whereas expansions were similar (88 and 121). On the *S. dulcis* branch, 106 expansions (289 genes gained) and 21 contractions (46 genes lost) were also significant at the branch level. Many of the largest *S. dulcis* expansions occurred in families with one or two copies in the other species and absent from *S. tuberosa* (46 of 106), such as cluster43, with 69 copies in *S. dulcis* and at most two in the other species.

Unlike the lineage-specific orthogroups, genes in families expanded in *S. dulcis* are not fragmented (median 355 amino acids, versus 285 in the proteome; 11.9% shorter than 100 amino acids), and only three have a transposable-element description. These families were enriched (Table S11) in NLR-type resistance genes (ADP binding, 130 genes; defence response, 65; response to other organism, 62), ABC xenobiotic transporters (18), serine endopeptidases (19) and apoplastic proteins (19), in addition to reverse-transcriptase terms (7–11 genes) that indicate residual TEs. Contracted families (Table S12) were dominated by serine/threonine kinases (53 genes), lectins (30), P-type calcium ATPases (17), auxin efflux transporters (10) and triterpenoid biosynthesis enzymes such as β-amyrin synthase (5). Across NLR orthogroups, *S. tuberosa* has the smallest repertoire of the eight species (188 genes), versus 328 in *S. dulcis*, 278–742 in the other Anacardiaceae and 351–522 in *Acer*. In the main NLR families, *S. dulcis* has copy numbers within the range of the other species, whereas *S. tuberosa* has fewer (e.g., RPP13-like, 23 versus 11, maximum 81 in the other species; RGA3-like, 16 versus 8, maximum 43; R2-like, 13 versus 8, maximum 36). Thus, the difference reflects retention of the ancestral defence repertoire in *S. dulcis* and its reduction in *S. tuberosa*, rather than an expansion in *S. dulcis*.

No family classically associated with drought tolerance (dehydrins, LEA proteins, aquaporins, NAC and DREB/ERF transcription factors, ABA-pathway PP2C phosphatases and SnRK2 kinases, heat shock proteins) showed a significant branch-level change in *S. dulcis* or *S. tuberosa*; the observed variations were of a single copy. The comparison in the opposite direction, however, revealed an asymmetry between the species. Of the 97 families expanded in *S. tuberosa* within Anacardiaceae (448 genes, 413 mapped onto our orthogroups; Table S3), several have fewer copies in *S. dulcis*, similar to the other species: GA20ox (21 versus 4 genes), germin-like proteins (11–12 versus 4), cellulose synthase-like B (10 versus 6), terpene synthases (7 versus 3), MLP-like proteins (4–7 versus 2), SAG13-like reductases (6 versus 3), exopolygalacturonases (6 versus 2), polyol transporters (4 versus 1), lignin peroxidases (4 versus 1) and XTH23 (4 versus 0). These families act on gibberellin signalling, cell-wall remodelling, specialised metabolism and the transport of osmotically active sugars, processes related to growth and water storage. Therefore, hypothesis 2 was partially supported: classic water-stress families did not differ, but *S. tuberosa*, from the Caatinga dry forest, gained lineage-specific expansions, whereas *S. dulcis*, from humid forest, retains the ancestral repertoire, including the defence genes.

The GA20ox expansion was the largest in *S. tuberosa*. Its 21 proteins share 82–96% identity with the *S. dulcis* GA20ox proteins and only ∼31% with GA3ox and GA2ox. Phylogenetic analysis placed all 21 *S. tuberosa* copies within the GA20-oxidase clade, in a *Spondias*-specific subfamily related to rice GA20ox2 (SD1) and Arabidopsis GA20ox5 (Fig. S4). Of the four *S. dulcis* genes of this subfamily, two have 1:1 orthologs in *S. tuberosa* and a third has two, whereas the fourth (NODE_8421) corresponds to a block of 16 nearly identical tandem copies on *S. tuberosa* chromosomes 14 (10 copies) and 7 (6 copies), indicating a recent, lineage-specific amplification. To exclude collapse of near-identical copies in the short-read assembly, read depth was measured in the four *S. dulcis* genes of this subfamily. All showed single-copy dosage in the three accessions (0.94–1.40), and no additional homologous contigs were found in the assembly, indicating that the amplification is specific to *S. tuberosa*. Given that *S. tuberosa* is the only *Spondias* species that develops water-storing root tubers, we suggest that this amplification may be related to tuber development, a hypothesis to be tested with expression data.

## 4. Discussion

### 4.1 A short-read draft genome of *S. dulcis*

The assembly recovered nearly the complete gene space of *S. dulcis* (95.9% complete BUSCO genes) and, anchored on the *S. tuberosa* genome, placed 79.3% of its length and 78.8% of the genes on 16 pseudochromosomes. Its size (275.9 Mb) matches the k-mer estimate (280.4 Mb) but corresponds to only about half of the genome size measured by flow cytometry (1C = 525.67 Mb; Martins et al. 2026). K-mer methods also underestimated genome size in *Spondias* in that study (409–429 Mb for *S. dulcis*), as expected for a repeat-rich genome sequenced at low coverage: abundant and homogeneous repeats, such as Athila elements and satellite DNA, are poorly captured by the k-mer model and collapse during assembly. Here, this was shown by the under-representation of Athila and satellites in the assembly relative to the reads. The assembly is therefore a reliable resource for the gene space, whereas repetitive DNA must be quantified from reads, and the reference-guided pseudochromosomes do not allow inferences on synteny or chromosomal rearrangements.

### 4.2 Repetitive DNA

Repetitive DNA made up about one third of the genome in the three accessions and was dominated by Ty3/*gypsy* Athila elements (∼16%). In a comparative analysis of seven *Spondias* taxa, Athila accounted for 14.98% of the *S. dulcis* genome but only 2.48% of the *S. tuberosa* genome, and *S. dulcis* had the largest repetitive fraction of the genus (45.55% versus 39.02%; Martins et al. 2026). The totals are not directly comparable with ours, because read sampling and cluster classification differed between the studies, but both agree that the amplification of Athila is the main feature that separates the repeatome of *S. dulcis*, the earliest-diverging lineage of the genus (Machado et al. 2015; Martins et al. 2026), from that of *S. tuberosa*, and that it accounts for the larger genome of *S. dulcis* (Martins et al. 2026).

Satellite DNA was the second most abundant component (∼8.7%). By GC content and abundance, the two major families probably correspond to the satellites described in the genus: the GC-rich family to StuSat2 (71.2% GC), located in terminal CMA⁺ heterochromatin, and the 145-bp family to StuSat1 (46.2% GC), associated with proximal heterochromatin (Martins et al. 2026). The abundance of the GC-rich satellite agrees with the larger number of CMA⁺ bands in *S. dulcis* (as *S. cytherea*) than in *S. tuberosa* (Almeida et al. 2007). Within *S. dulcis*, repeat composition was nearly identical among accessions from Indonesia and Brazil, the only qualitative difference being the GC-rich variant CL41, not detected in mirim. This low intraspecific variation agrees with the conserved repeatome of the genus (Martins et al. 2026) and with the low genetic diversity expected for a self-compatible species introduced into Brazil.

### 4.3 Gene family evolution

No family classically associated with drought tolerance changed significantly in either species, indicating that the adaptation of *S. tuberosa* to the Caatinga did not involve expansion of the canonical water-stress repertoire. The differences were instead asymmetric. *S. dulcis* retains an NLR repertoire similar to that of the other Anacardiaceae, whereas *S. tuberosa* has the smallest NLR repertoire of the eight species. A reduction of resistance genes in a dry-forest species is compatible with lower pathogen pressure in semi-arid environments, a hypothesis that remains to be tested.

Conversely, *S. tuberosa* gained lineage-specific expansions in families related to growth, cell-wall remodelling, specialised metabolism and sugar transport, of which GA20ox was the largest (21 versus four genes). Read depth showed that the four *S. dulcis* genes are single copy, so this difference is not an artefact of the short-read assembly. GA20ox catalyses rate-limiting steps of gibberellin biosynthesis, and changes in its activity alter plant stature, as in the semi-dwarf rice *sd1* mutant (Sasaki et al. 2002), and storage-organ formation, as in potato, in which altered GA20ox expression changed tuber induction and yield (Carrera et al. 2000). Because *S. tuberosa* is the only *Spondias* species with water-storing root tubers, the amplification of a GA20ox subfamily is a candidate for the development of this organ, and the expansions of polyol transporters and cell-wall enzymes may contribute to storage and osmotic adjustment. Expression analyses in roots and tubers are needed to test these candidates.

### 4.4 S-locus homozygosity

All genes of the *S. tuberosa* self-incompatibility system (Silva et al. 2026) have orthologs in *S. dulcis*, and the candidate S-RNase is structurally intact, with a complete reading frame, signal peptide, both catalytic histidines and a basic isoelectric point. However, the three accessions, from Indonesia and Brazil, carry the same S-RNase allele in homozygous state, with full dosage and no heterozygous sites. Under functional gametophytic self-incompatibility, pollen carrying the same S-allele as the style is rejected, so S-locus homozygotes cannot arise from compatible crosses, and plants sharing a single allele would be cross-incompatible. The homozygosity observed therefore indicates that self-incompatibility does not operate in *S. dulcis*. As the S-RNase shows no structural defect, the breakdown probably lies in pollen-side factors or modifier genes, which our data cannot resolve. This conclusion agrees with the low heterozygosity of *S. dulcis* (Santos et al. 2026), in contrast with the outcrossing populations of *S. tuberosa* (Balbino et al. 2019), and is reinforced by clonal propagation and possible founder effects in Brazil. Controlled self-pollinations and pollen-tube growth assays are needed to confirm self-compatibility.

## 5. Conclusions

The draft genome of *S. dulcis* is a reliable representation of its gene space and a resource for comparative and applied studies in *Spondias*. (1) The repeatome of *S. dulcis* differs from that of *S. tuberosa* mainly by the amplification of Ty3/*gypsy* Athila elements and is nearly identical among accessions. (2) The two species do not differ in classic water-stress families; instead, *S. tuberosa* lost NLR genes and gained lineage-specific expansions, including a GA20ox subfamily that is a candidate for root tuber development. (3) S-locus homozygosity shared by Asian and Brazilian accessions indicates that gametophytic self-incompatibility does not operate in *S. dulcis*. Expression analyses and pollination experiments are the next steps to test these candidates.

## Acknowledgements

We thank the Federal University of Alagoas for laboratories and scientific support and the Fundação de Amparo à Pesquisa do Estado de Alagoas (FAPEAL) for funding this project. C.A. received a productivity fellowship from CNPq.

## Statements and Declarations

### Author contributions

TR and CA performed data analysis and wrote the manuscript.

### Ethics approval

Not applicable.

### Data Archiving Statement

Raw Illumina reads are available in the DDBJ/NCBI Sequence Read Archive under accessions DRR186130 and DRR186131 (Indonesia), SRR38679518 (mirim) and SRR38680741 (cajarana). The genome assembly and annotation were deposited in GenBank under BioProject PRJNA939107 and BioSample SAMN33551107; the GenBank version excludes sequences shorter than 1 kb and 107 contigs flagged by the NCBI Foreign Contamination Screen and contains 28,794 genes. The version analysed in this study (pseudochromosomes, AGP file, gene models in GFF3, predicted proteins, PANNZER2 annotation and the repeat library dulcis_RE2_RM2.lib), all scripts and the intermediate data files needed to reproduce the tables and figures are available at Zenodo (https://doi.org/10.5281/zenodo.25719345) and as Online Resource 1. Supplementary Tables S1–S12 and Figs. S1–S4 are available as Online Resources.

## Supplementary figure legends (Online Resources)

**Fig. S1** BUSCO assessment of the *Spondias dulcis* draft genome against the eudicots_odb10 lineage (n = 2,326). (a) Assembly (genome mode): C = 2,231 [S = 2,217, D = 14], F = 68, M = 27. (b) Predicted proteome (protein mode): C = 2,220 [S = 2,195, D = 25], F = 71, M = 35. C, complete; S, complete and single-copy; D, complete and duplicated; F, fragmented; M, missing.

**Fig. S2** K-mer analyses of *S. dulcis* (k = 21). (a) GenomeScope2 profile from all reads on a log–log scale, showing the observed k-mer spectrum, the full model, the unique-sequence fit, the error k-mers and the expected k-mer peaks (dashed lines); model parameters are given above the plot. (b) Merqury copy-number spectrum (spectra-cn) of the assembly: k-mer multiplicity in the reads, coloured by the number of times each k-mer occurs in the assembly (read-only, k-mers absent from the assembly; 1, 2, 3, 4 and > 4 copies).

**Fig. S3** Maximum-likelihood phylogeny of T2 RNases inferred with IQ-TREE 2 under the WAG+R4 model. *Spondias dulcis* sequences are in bold red and *S. tuberosa* sequences in blue; reference T2 RNases from UniProt are in black, and the fungal T2 RNases of *Aspergillus oryzae* and *Rhizopus niveus* were used as outgroup. The *S. dulcis* S-RNase is sister to the two *S. tuberosa* S-RNase alleles within class III. Black dots mark nodes with SH-aLRT ≥ 80 and UFBoot ≥ 95 (1,000 replicates each). Scale bar, substitutions per site.

**Fig. S4** Maximum-likelihood phylogeny of gibberellin-related 2-oxoglutarate-dependent dioxygenases (GA20ox, GA3ox and GA2ox) inferred with IQ-TREE 3.1.4 under the Q.PFAM+I+G4 model from a trimAl-trimmed MAFFT alignment. *Spondias dulcis* proteins are in bold red, *S. tuberosa* proteins in blue and *Arabidopsis thaliana* and *Oryza sativa* references in black; the tree is rooted with A. thaliana flavanone 3-hydroxylase (F3H). All 21 *S. tuberosa* GA20ox copies fall in a *Spondias*-specific subfamily related to O. sativa GA20ox2 (SD1) and A. thaliana GA20ox5, which contains four *S. dulcis* genes. Black dots mark nodes with SH-aLRT ≥ 80 and UFBoot ≥ 95 (1,000 replicates each). Scale bar, substitutions per site.

