## Supplementary figures and images for "A reference-guided draft genome of *Spondias dulcis* (Anacardiaceae): repeat landscape, S-locus homozygosity and gene family evolution"

### FigS1

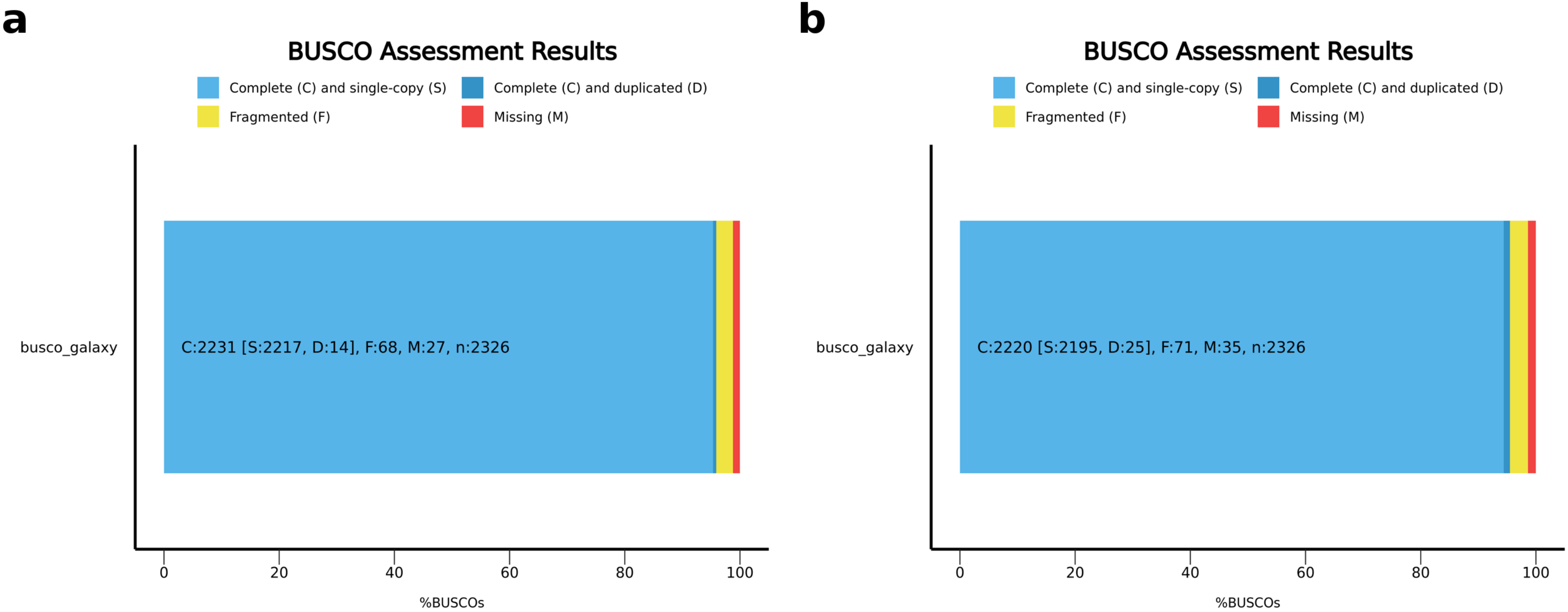

a
BUSCO Assessment Results
Complete (C) and single-copy (S)
Complete (C) and duplicated (D)
Fragmented (F)
Missing (M)
busco_galaxy
C:2231 [S:2217, D:14], F:68, M:27, n:2326
0
20
40
60
80
100
%BUSCOs
b
BUSCO Assessment Results
Complete (C) and single-copy (S)
Complete (C) and duplicated (D)
Fragmented (F)
Missing (M)
busco_galaxy
C:2220 [S:2195, D:25], F:71, M:35, n:2326
0
20
40
60
80
100
%BUSCOs

### FigS2

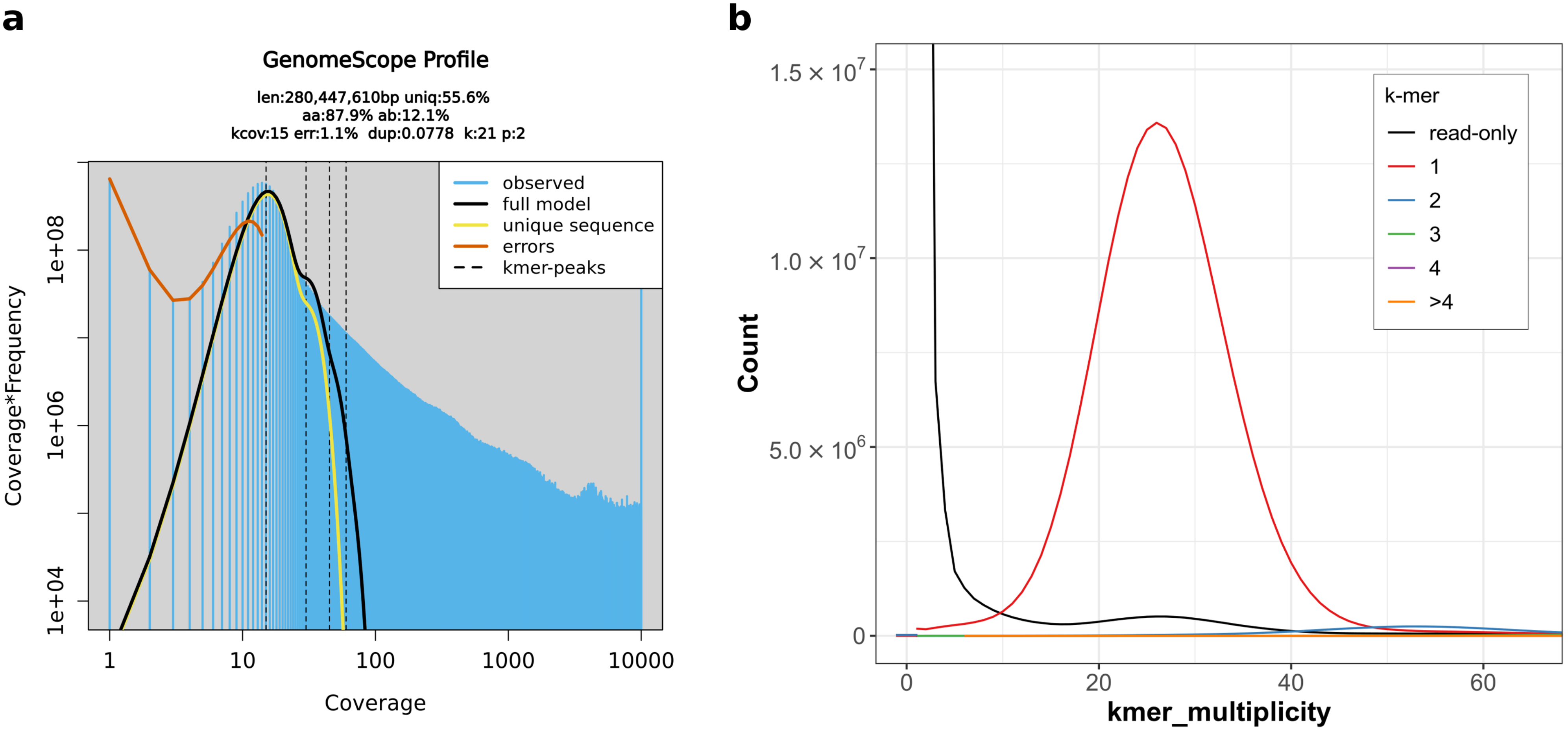

a
GenomeScope Profile
len:280,447,610bp uniq:55.6%
aa:87.9% ab:12.1%
kcov:15 err:1.1%  dup:0.0778  k:21 p:2
observed
full model
unique sequence
errors
kmer-peaks
Coverage*Frequency
1e+08
1e+06
1e+04
1
10
100
1000
10000
Coverage
b
$1.5 \times 10^7$
$1.0 \times 10^7$
$5.0 \times 10^6$
0
Count
k-mer
read-only
1
2
3
4
>4
0
20
40
60
kmer_multiplicity

### FigS3

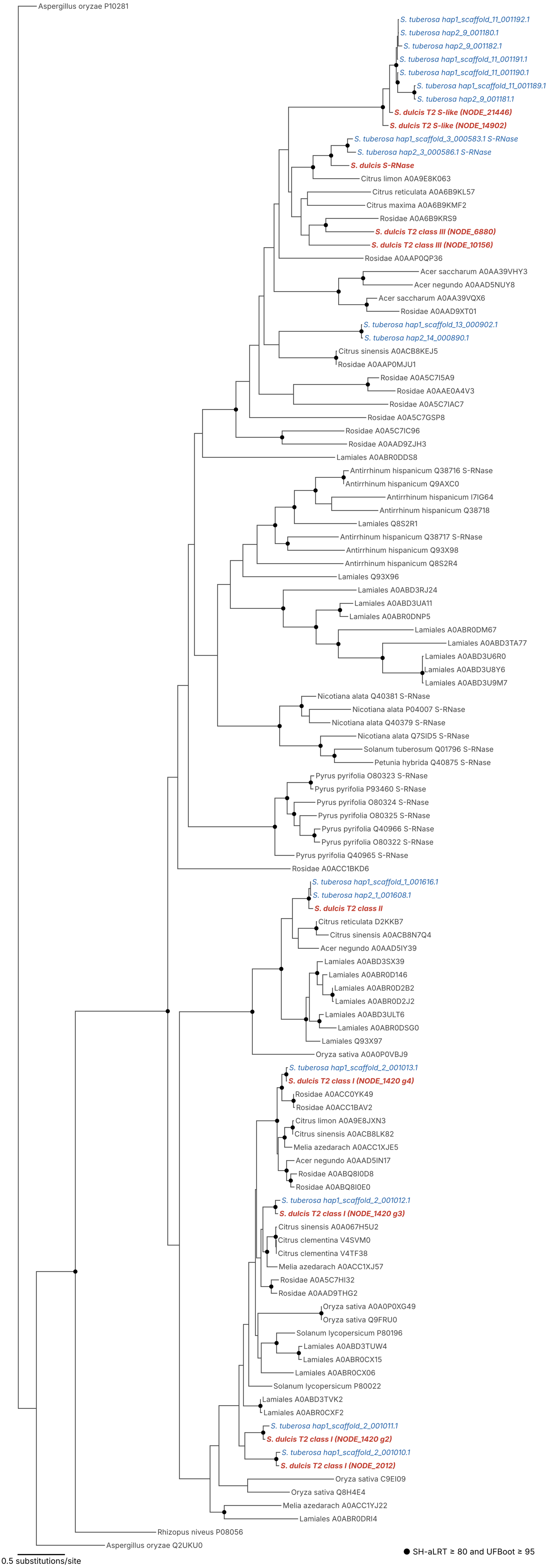

Aspergillus oryzae P10281
S. tuberosa hap1_scaffold_11_001192.1
S. tuberosa hap2_9_001180.1
S. tuberosa hap2_9_001182.1
S. tuberosa hap1_scaffold_11_001191.1
S. tuberosa hap1_scaffold_11_001190.1
S. tuberosa hap1_scaffold_11_001189.1
S. tuberosa hap2_9_001181.1
S. dulcis T2 S-like (NODE_21446)
S. dulcis T2 S-like (NODE_14902)
S. tuberosa hap1_scaffold_3_000583.1 S-RNase
S. tuberosa hap2_3_000586.1 S-RNase
S. dulcis S-RNase
Citrus limon A0A9E8K063
Citrus reticulata A0A6B9KL57
Citrus maxima A0A6B9KMF2
Rosidae A0A6B9KRS9
S. dulcis T2 class III (NODE_6880)
S. dulcis T2 class III (NODE_10156)
Rosidae A0AAP0QP36
Acer saccharum A0AA39VHY3
Acer negundo A0AAD5NUY8
Acer saccharum A0AA39VQX6
Rosidae A0AAD9XT01
S. tuberosa hap1_scaffold_13_000902.1
S. tuberosa hap2_14_000890.1
Citrus sinensis A0ACB8KEJ5
Rosidae A0AAP0MJU1
Rosidae A0A5C7I5A9
Rosidae A0AAE0A4V3
Rosidae A0A5C7IAC7
Rosidae A0A5C7GSP8
Rosidae A0A5C7IC96
Rosidae A0AAD9ZJH3
Lamiales A0ABR0DDS8
Antirrhinum hispanicum Q38716 S-RNase
Antirrhinum hispanicum Q9AXC0
Antirrhinum hispanicum I7IG64
Antirrhinum hispanicum Q38718
Lamiales Q8S2R1
Antirrhinum hispanicum Q38717 S-RNase
Antirrhinum hispanicum Q93X98
Antirrhinum hispanicum Q8S2R4
Lamiales Q93X96
Lamiales A0ABD3RJ24
Lamiales A0ABD3UA11
Lamiales A0ABR0DNP5
Lamiales A0ABR0DM67
Lamiales A0ABD3TA77
Lamiales A0ABD3U6R0
Lamiales A0ABD3U8Y6
Lamiales A0ABD3U9M7
Nicotiana alata Q40381 S-RNase
Nicotiana alata P04007 S-RNase
Nicotiana alata Q40379 S-RNase
Nicotiana alata Q7SID5 S-RNase
Solanum tuberosum Q01796 S-RNase
Petunia hybrida Q40875 S-RNase
Pyrus pyrifolia O80323 S-RNase
Pyrus pyrifolia P93460 S-RNase
Pyrus pyrifolia O80324 S-RNase
Pyrus pyrifolia O80325 S-RNase
Pyrus pyrifolia Q40966 S-RNase
Pyrus pyrifolia O80322 S-RNase
Pyrus pyrifolia Q40965 S-RNase
Rosidae A0ACC1BKD6
S. tuberosa hap1_scaffold_1_001616.1
S. tuberosa hap2_1_001608.1
S. dulcis T2 class II
Citrus reticulata D2KKB7
Citrus sinensis A0ACB8N7Q4
Acer negundo A0AAD5IY39
Lamiales A0ABD3SX39
Lamiales A0ABR0D146
Lamiales A0ABR0D2B2
Lamiales A0ABR0D2J2
Lamiales A0ABD3ULT6
Lamiales A0ABR0DSG0
Lamiales Q93X97
Oryza sativa A0A0P0VBJ9
S. tuberosa hap1_scaffold_2_001013.1
S. dulcis T2 class I (NODE_1420 g4)
Rosidae A0ACC0YK49
Rosidae A0ACC1BAV2
Citrus limon A0A9E8JXN3
Citrus sinensis A0ACB8LK82
Melia azedarach A0ACC1XJE5
Acer negundo A0AAD5IN17
Rosidae A0ABQ8I0D8
Rosidae A0ABQ8I0E0
S. tuberosa hap1_scaffold_2_001012.1
S. dulcis T2 class I (NODE_1420 g3)
Citrus sinensis A0A067H5U2
Citrus clementina V4SVM0
Citrus clementina V4TF38
Melia azedarach A0ACC1XJ57
Rosidae A0A5C7HI32
Rosidae A0AAD9THG2
Oryza sativa A0A0P0XG49
Oryza sativa Q9FRU0
Solanum lycopersicum P80196
Lamiales A0ABD3TUW4
Lamiales A0ABR0CX15
Lamiales A0ABR0CX06
Solanum lycopersicum P80022
Lamiales A0ABD3TVK2
Lamiales A0ABR0CXF2
S. tuberosa hap1_scaffold_2_001011.1
S. dulcis T2 class I (NODE_1420 g2)
S. tuberosa hap1_scaffold_2_001010.1
S. dulcis T2 class I (NODE_2012)
Oryza sativa C9EI09
Oryza sativa Q8H4E4
Melia azedarach A0ACC1YJ22
Lamiales A0ABR0DRI4
Rhizopus niveus P08056
Aspergillus oryzae Q2UKU0
0.5 substitutions/site
● SH-aLRT ≥ 80 and UFBoot ≥ 95

### FigS4

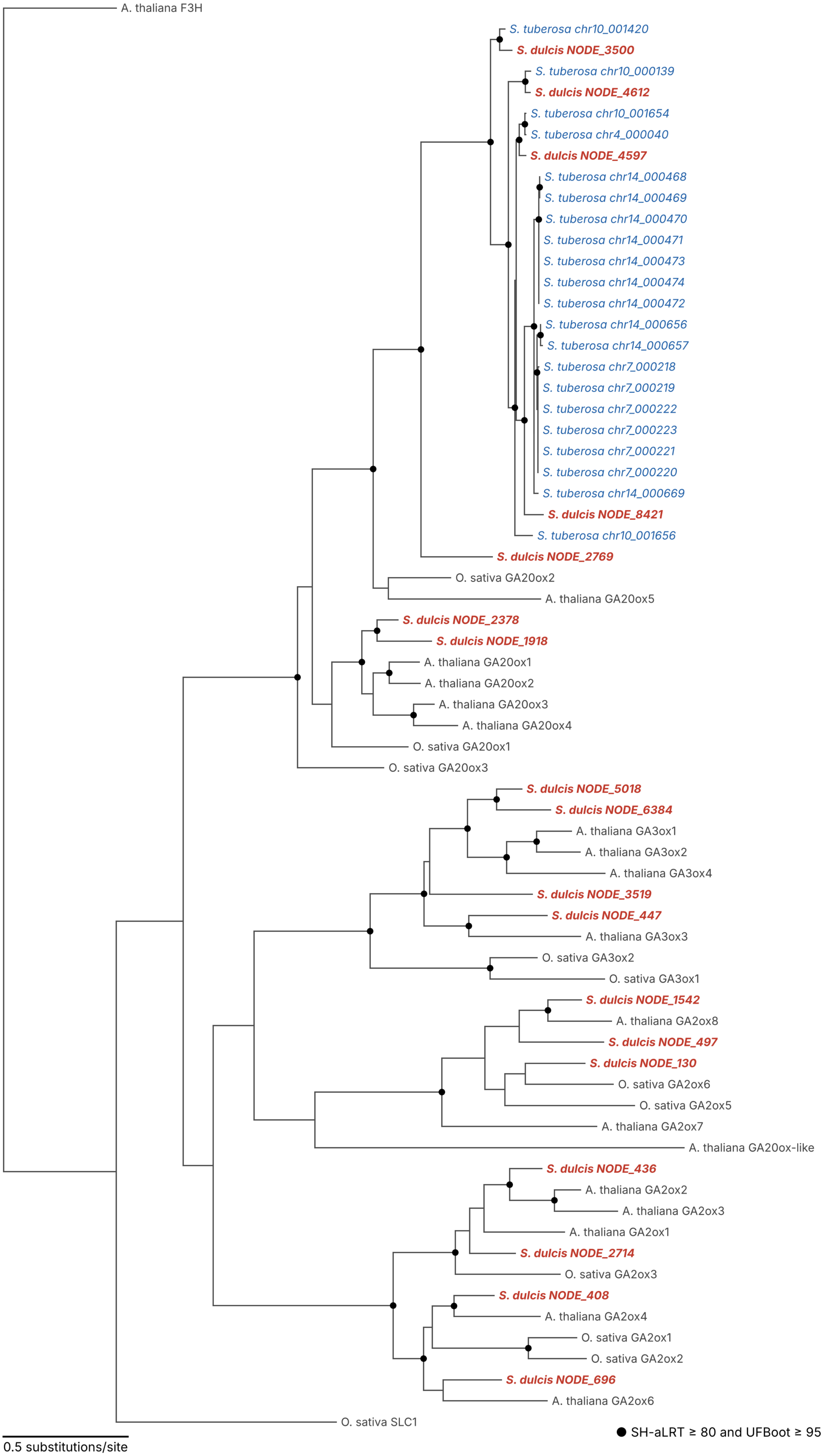

A. thaliana F3H
S. tuberosa chr10_001420
S. dulcis NODE_3500
S. tuberosa chr10_000139
S. dulcis NODE_4612
S. tuberosa chr10_001654
S. tuberosa chr4_000040
S. dulcis NODE_4597
S. tuberosa chr14_000468
S. tuberosa chr14_000469
S. tuberosa chr14_000470
S. tuberosa chr14_000471
S. tuberosa chr14_000473
S. tuberosa chr14_000474
S. tuberosa chr14_000472
S. tuberosa chr14_000656
S. tuberosa chr14_000657
S. tuberosa chr7_000218
S. tuberosa chr7_000219
S. tuberosa chr7_000222
S. tuberosa chr7_000223
S. tuberosa chr7_000221
S. tuberosa chr7_000220
S. tuberosa chr14_000669
S. dulcis NODE_8421
S. tuberosa chr10_001656
S. dulcis NODE_2769
O. sativa GA20ox2
A. thaliana GA20ox5
S. dulcis NODE_2378
S. dulcis NODE_1918
A. thaliana GA20ox1
A. thaliana GA20ox2
A. thaliana GA20ox3
A. thaliana GA20ox4
O. sativa GA20ox1
O. sativa GA20ox3
S. dulcis NODE_5018
S. dulcis NODE_6384
A. thaliana GA3ox1
A. thaliana GA3ox2
A. thaliana GA3ox4
S. dulcis NODE_3519
S. dulcis NODE_447
A. thaliana GA3ox3
O. sativa GA3ox2
O. sativa GA3ox1
S. dulcis NODE_1542
A. thaliana GA2ox8
S. dulcis NODE_497
S. dulcis NODE_130
O. sativa GA2ox6
O. sativa GA2ox5
A. thaliana GA2ox7
A. thaliana GA20ox-like
S. dulcis NODE_436
A. thaliana GA2ox2
A. thaliana GA2ox3
A. thaliana GA2ox1
S. dulcis NODE_2714
O. sativa GA2ox3
S. dulcis NODE_408
A. thaliana GA2ox4
O. sativa GA2ox1
O. sativa GA2ox2
S. dulcis NODE_696
A. thaliana GA2ox6
O. sativa SLC1
0.5 substitutions/site
● SH-aLRT ≥ 80 and UFBoot ≥ 95
